# Symbiont signals and strain confounding in 591 public RNA-seq libraries from pesticide studies of whiteflies, thrips and mites

**DOI:** 10.64898/2026.12.22.776115

**Authors:** Vaibhav K. Chaudhari, Tushar R. Darji

## Abstract

Whole-body RNA sequencing can capture transcripts from an arthropod and its bacterial symbionts. Whether those data can separate symbiont-associated expression from differences between host strains depends on how the original experiments were designed. We screened 591 libraries from 45 pesticide-related BioProjects for six bacterial genera and examined the contrasts available for testing host detoxification gene expression.

Of 3,546 library–genus pairs, 619 passed both classification and marker-supported mapping criteria, 1,407 passed only one and 1,520 passed neither. A rule selected against published host-lineage expectations detected 106 of 111 expected positives. Of 105 expected negatives, 66 remained uncertain. No calibration pair involved *Cardinium*, the only genus that yielded eligible expression contrasts.

Six projects contributed 56 libraries. Three contained both call classes within experimental groups. Only one met additional mapping and replication criteria, with two detections and four non-detections across two mixed groups. All four non-detections contained low levels of *Cardinium* RNA. The primary analysis found no consistent enrichment of four detoxification gene families (minimum Holm-adjusted *P* = 0.747). Three families showed enrichment in a four-project adjusted analysis. In the three projects with mixed groups, enrichment depended on the assumed correlation among genes. Mitochondrial barcode comparisons also flagged four runs in three mite projects for host verification.

The main constraint on inference was the distribution of symbiont signals across experimental groups. Matched infection assays, voucher-linked host identities and replication within host backgrounds would make resistance transcriptomes more informative for symbiosis research.

## Introduction

A comparison between a pesticide-resistant colony and a susceptible colony can yield two striking observations. Transcripts from a bacterial symbiont occur principally in one colony, and the same colony shows higher expression of detoxification genes. Even perfect identification of the bacterium leaves a problem. If all bacterial detections come from a single colony, the data cannot distinguish the association with the bacterium from any other difference between the colonies.

Experimental studies give reason to look for such associations. In the two-spotted spider mite *Tetranychus urticae*, Ye et al. (2024) linked *Wolbachia* infection to enhanced detoxification and greater survival after pesticide exposure. In the whitefly *Bemisia tabaci*, Liu et al. (2023) found lower expression of several detoxification genes, including cytochrome P450 genes, in *Cardinium*-infected whiteflies feeding on cotton. These studies concern different bacteria, hosts and exposures. A comparison across archived experiments must therefore specify which biological contrast can be recovered from each study.

Public sequencing archives offer considerable scope for detecting bacterial sequences in arthropod samples (Pascar & Chandler, 2018). Resistance studies present two particular difficulties. First, the amount and distribution of bacterial RNA depend on transcription and library preparation. A classifier can assign many fragments to a genus even when few reads cover its diagnostic markers. Second, the libraries that give the clearest detections may offer little information about differences within a strain. A bacterial signal shared by every replicate of one line is informative about the sequenced material but contributes no independent contrast within that line.

Host identity can further complicate reuse. Whitefly mitochondrial lineages differ in the bacterial associations reported in population surveys (Parrella et al., 2014; Karut et al., 2017). A comparison across lineages could attribute host divergence to a symbiont. In mites, an unexpected mitochondrial assignment could reflect an incomplete reference panel, a mixed sample or a discrepancy in the deposited species name.

We examined how often public RNA-seq studies of pesticide resistance, selection or exposure in whiteflies, thrips and mites permit a comparison within an experimental group. We first quantified agreement between sequence classification and marker-supported mapping for *Wolbachia, Cardinium, Rickettsia, Spiroplasma, Arsenophonus* and *Hamiltonella*. We then asked which contrasts remained after accounting for group membership, host identity and mapping quality.

Finally, we examined whether the evidence for enrichment of detoxification gene families persisted when the same projects were analysed under different assumptions about correlation among genes.

## Materials and methods

### Study selection and unit of analysis

We retrieved Sequence Read Archive (SRA) metadata for Thysanoptera and Aleyrodidae on 27 November 2026 and for Tetranychidae and Phytoseiidae on 29 November 2026. We screened BioProjects with at least six RNA-seq runs for evidence of insecticide or acaricide exposure, selection or resistance in the study description, associated publication or sample records. We retained three smaller or unreplicated insect projects for descriptive screening. We used BioProject as the study identifier and merged repeated sequencing runs of the same library before assigning a bacterial call (Table S1).

The original plan required five eligible projects for the expression analysis. Four insect projects qualified after calibration. The dated amendment of 29 November extended eligibility to mites before the mite screen. The same detection rule applied to both host groups. The expression protocol dated 1 December replaced the initial pooled DESeq2 proposal with study-specific competitive gene-set tests before expression analysis. These were internal, dated analysis decisions (Chaudhari & Darji, 2026a).

### Sequence processing and detection

We subsampled up to 10 million read pairs per run with seqkit 2.14.0 (seed 11) and trimmed reads with fastp 1.4.0. The minimum retained length was 50 bases, reduced to 30 for libraries with mean read length below 60 bases. Kraken2 2.17.2 used the Standard database of 22 October 2026 and counted assignments to a genus and its descendants (Wood et al., 2019). In parallel, minimap2 2.31 mapped reads to 626 target and 57 decoy assemblies (Li, 2018). We masked panel regions matching host sequences at ≥90% identity over ≥120 bases, including 75 flanking bases on either side.

We counted mates as one fragment, required ≥90% identity over ≥80% of the read for mapping and discarded ties between genera. We report abundance as reads per million (RPM), counting trimmed fragments as the denominator. Marker breadth was the fraction of concatenated marker bases covered at least twice on the best-supported genome. Markers comprised 16S rRNA, *groEL, ftsZ* and *gyrB*, with *gltA* added for *Rickettsia* and *groEL* omitted for *Spiroplasma*. We averaged lane RPM values and retained the largest lane breadth. Weighting RPM by fragment count changed no call in 25 multilane libraries (Table S1c).

### Three possible calls

The classifier passed at the RPM threshold. Mapping required both the RPM and breadth thresholds. We recorded detection when both passed, uncertainty when one passed and non-detection when neither passed. These terms describe RNA evidence. The historical labels “infected” and “uninfected” in the data files correspond to detection and non-detection, respectively.

### Calibration against published expectations

No matched PCR measurements were available for the sequenced material. We therefore assigned expectations to 216 library–genus pairs from 160 libraries in 15 insect projects (Table S2). Competitive mitochondrial mapping required ≥97% identity and a margin of 0.005 in identity proportion over the next reference. For *B. tabaci*, the dominant lineage had to account for at least 75% of assigned fragments. The calibration protocol excluded six libraries labelled *Thrips tabaci* in PRJNA1255863 because of a mitochondrial discrepancy. They remained in the descriptive inventory under their deposited name.

We expected *Hamiltonella* in MEAM1 and MED-Q1, *Rickettsia* in MED-Q2 and no *Hamiltonella* in MED-Q2 (Parrella et al., 2014; Karut et al., 2017). For *Trialeurodes vaporariorum*, we expected *Arsenophonus* and assumed absence of *Hamiltonella* and *Rickettsia* (Kapantaidaki et al., 2015). We used the *Wolbachia* non-detections of Kumm and Moritz (2008) for *Frankliniella occidentalis* and *T. tabaci*. We repeated calibration without the *T. tabaci* assumption because Randive et al. (2024) reported *Wolbachia* in Indian onion thrips. Preliminary screening had already identified *Cardinium* patterns, so the calibration protocol excluded this genus.

The initial rule required 10 RPM and 30% breadth. Before scoring alternatives, we specified two RPM cutoffs and six breadth cutoffs (Table 1). We maximised the proportion of expected positives detected, subject to at least 95% of expected negatives remaining outside the detected class. Ties favoured higher breadth and then higher RPM. We retained uncertain calls in the denominator and examined stability by omitting one project or one expectation group at a time. These analyses assess agreement with assumptions about host populations.

**Table 1.** Outcomes for 12 screening rules in 216 library–genus pairs. The first three count columns partition the 111 expected positives. The next three partition the 105 expected negatives.

| **RPM** | **Breadth** | **D (+)** | **U (+)** | **N (+)** | **D (−)** | **U (−)** | **N (−)** | **D (+) %** | **U + N (−) %** |
|---|---|---|---|---|---|---|---|---|---|
| 10 | 30% | 58 | 52 | 1 | 0 | 67 | 38 | 52.3 | 100.0 |
| 10 | 20% | 76 | 35 | 0 | 0 | 67 | 38 | 68.5 | 100.0 |
| 10 | 15% | 94 | 17 | 0 | 0 | 67 | 38 | 84.7 | 100.0 |
| 10 | 10% | 103 | 8 | 0 | 1 | 66 | 38 | 92.8 | 99.0 |
| **10** | **5%** | **106** | **5** | **0** | **1** | **66** | **38** | **95.5** | **99.0** |
| 10 | 0% | 110 | 1 | 0 | 37 | 33 | 35 | 99.1 | 64.8 |
| 50 | 30% | 30 | 49 | 32 | 0 | 57 | 48 | 27.0 | 100.0 |
| 50 | 20% | 37 | 42 | 32 | 0 | 57 | 48 | 33.3 | 100.0 |
| 50 | 15% | 51 | 28 | 32 | 0 | 57 | 48 | 45.9 | 100.0 |
| 50 | 10% | 58 | 21 | 32 | 1 | 56 | 48 | 52.3 | 99.0 |
| 50 | 5% | 60 | 19 | 32 | 1 | 56 | 48 | 54.1 | 99.0 |
| 50 | 0% | 63 | 16 | 32 | 12 | 51 | 42 | 56.8 | 88.6 |

Each triplet gives detections (D), uncertain calls (U) and non-detections (N). Positive agreement is D/111. The last column gives (U + N)/105 for expected negatives, the criterion used in rule selection. Bold indicates the selected rule. Percentages are rounded to one decimal place.

### Selecting expression contrasts

We required at least two detected and two non-detected libraries for one genus in a project and excluded uncertain calls. We restricted PRJEB17859 to MED-Q1 because the alternative *Rickettsia* contrast tracked the MEAM1–MED split. In PRJNA610897 we excluded libraries with less than 75% mitochondrial support for the deposited species. We retained PRJNA910161 in the primary analysis as specified in the protocol and examined its exclusion separately.

We defined a mixed group as an experimental group containing both call classes. After inspecting the data, we applied two additional criteria. Every library in a project had to map at least 50% of fragments to the host reference, and the mixed groups together had to contain at least two libraries in each class. This replication criterion applies across mixed groups within a project. It does not require two of each class in each group.

### Expression models and sensitivity analyses

For expression analysis we used up to 30 million read pairs per run. Salmon 1.10.3 quantified protein-coding RefSeq transcripts with genomic decoys, selective alignment and sequence and GC bias correction (Patro et al., 2017). References were *B. tabaci* MEAM1 (GCF_001854935.1) and *T. urticae* (GCF_000239435.1) (Chen et al., 2016; Grbić et al., 2011). We aggregated estimates with tximport 1.34.0 using length-scaled TPM counts (Soneson et al., 2016). Within each project we filtered genes by call class with filterByExpr, applied trimmed mean of M values normalisation and used voom precision weights in limma 3.62.1 with edgeR 4.4.0 under R 4.4.3 (Robinson et al., 2010; Law et al., 2014).

We assigned genes by RefSeq product name to cytochrome P450 monooxygenases (P450), glutathione S-transferases (GST), carboxyl/cholinesterases (CCE) and ATP-binding cassette transporters (ABC). UDP-glycosyltransferases (UGT) were secondary. We tested sets of at least three expressed genes with camera (Wu & Smyth, 2012). This competitive test compares the family with genes outside it. The primary model included call class alone and fixed the inter-gene correlation at 0.01.

We converted each two-sided P value to a signed standard normal deviate, positive for higher relative expression with detection. Stouffer’s combined Z was the weighted sum divided by the square root of the sum of squared weights. Each weight was the square root of the project’s included library count. The protocol required Holm-adjusted *P* < 0.05 across four primary families plus consistent direction in sensitivity analyses. Planned checks omitted PRJNA910161 or PRJNA1028369 separately and used adjusted models where estimable. Three projects allowed adjustment for group. PRJNA932705 allowed adjustment for resistance status only.

We subsequently estimated correlations by family, examined the self-contained fry test and restricted comparisons by mapping quality and replication (Table S3). We then recombined the unrounded study results for identical project subsets under both correlation assumptions, applying Holm correction within each analysis. We also reapplied all 12 detection rules to the fixed 56-library sample to assess the stability of group contrasts (Table S5). These comparisons were exploratory.

### Exploratory analysis of PRJEB17859

We modelled *Cardinium* mapping abundance as log_2_ (1 + RPM) with and without dose group. We also repeated the binary P450 test with estimated correlation after omitting each library in turn. For the continuous model without dose adjustment, we used the Benjamini–Hochberg adjusted values from limma across all filtered genes before extracting P450s. The CYP3 group comprises products annotated as CYP6 or CYP9. This gene-level analysis followed inspection of the family results. Adjustment across genes does not account for selection of the project or model.

### Mitochondrial checks of mite identity

We selected 16 runs from eight projects with mitochondrial discrepancies and four controls. We compared the first three million reads per run with 913 GenBank records for 17 mite species, retrieved on 2 December 2026 with a search for cytochrome c oxidase subunit I (COI). We built a consensus against the most frequently matched reference at minimum depth three using SAMtools 1.25 (Danecek et al., 2021). Alignment to the COX1 gene of *T. urticae* (NC_010526) later showed that 22 of the 913 records were nuclear ribosomal RNA or internal transcribed spacer sequences. We therefore assessed the host only in runs whose consensus was COI and listed the others as not assessed. We inspected the best alignments per species spanning at least 300 bases and kept all original host labels (Table S4). The label *Tetranychus cinnabarinus* is retained as an archive category without assuming that it represents a species distinct from *T. urticae*.

## Results

### Two detection methods agreed in 60.3% of pairs

Of 634 inventoried runs, two were duplicate uploads and two could not be unpacked as paired reads. The remaining 630 runs represented 220 insect and 371 mite libraries in 20 and 25 projects, respectively. Both methods passed for 619 of 3,546 pairs (17.5%) and neither passed for 1,520 (42.9%) (Fig. 1). Among the 1,407 uncertain pairs, 1,289 passed only the classifier and 118 passed only the mapping criteria. Of the 1,289, 880 were below 10 mapping RPM and 409 reached that abundance but failed the marker requirement. Only 157 had zero reported mapping RPM. For three *Rickettsia* pairs with breadth rounded to 5.0%, we retained the original uncertain calls (Table S5h).

**Figure 1.**
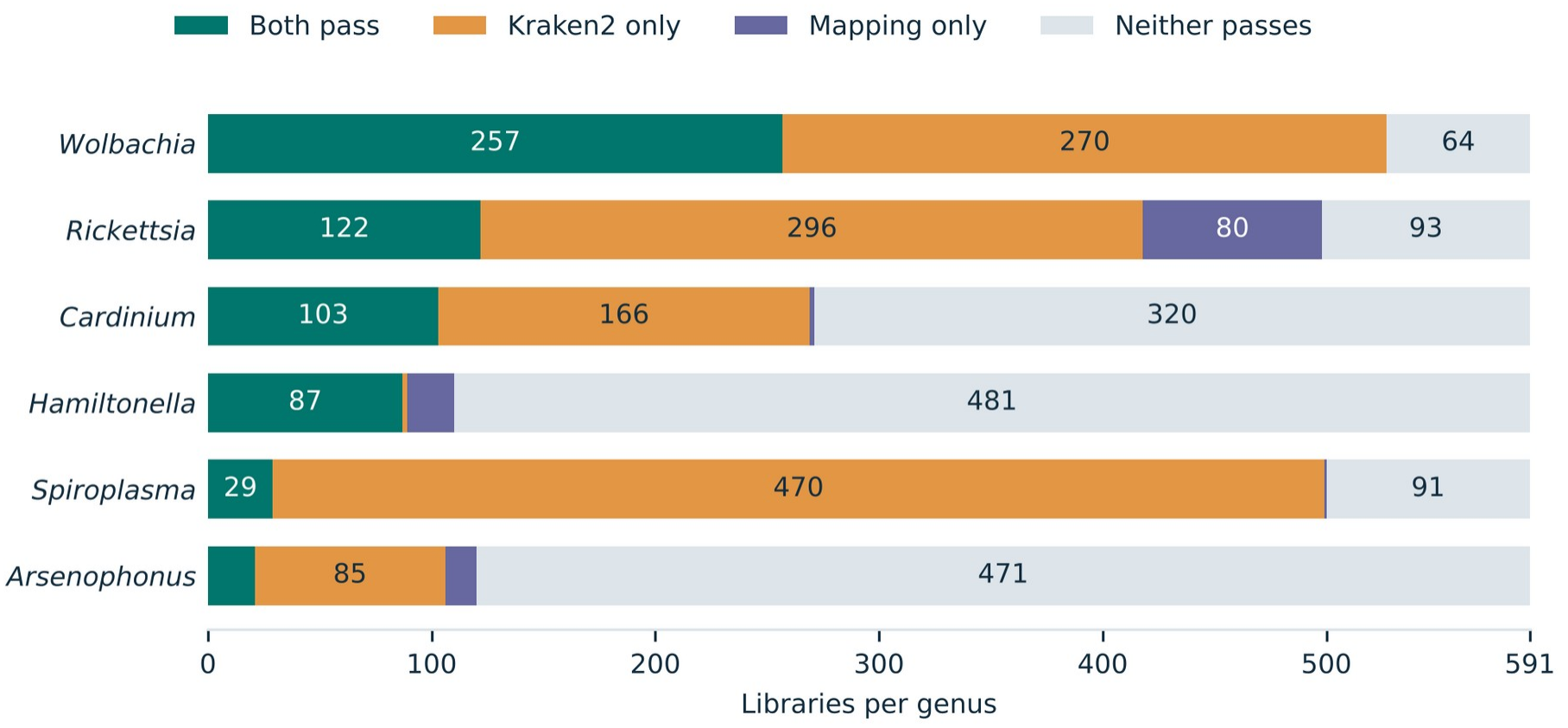
Agreement by bacterial genus across 591 libraries. The two middle segments form the uncertain class. Mapping requires ≥10 RPM and ≥5% marker breadth. Segments with fewer than 28 libraries are unlabelled. Table S5a gives every count.

### Calibration retained a large uncertain class

At 10 RPM, lowering the breadth requirement from 30% to 5% raised detections from 58 to 106 among 111 expected positives (Table 1). The initial rule missed all 16 expected *Rickettsia* detections in MED-Q2 and all 20 expected *Arsenophonus* detections in *T. vaporariorum*. The selected rule recovered 16 and 17, respectively. Removing the breadth requirement altogether added four expected positives and 36 detections among expected negatives.

The selected rule left 104 of 105 expected negatives outside the detected class. Only 38 of the 105 (36.2%) were non-detections. The remaining 66 uncertain pairs comprised 34 *T. tabaci* and 14 *F. occidentalis* libraries screened for *Wolbachia*, and 18 *T. vaporariorum* libraries screened for *Rickettsia*. The one detection was *Wolbachia* in *F. occidentalis* run SRR39453145.

The same rule was selected after omitting each project or expectation group in turn and after excluding the 34 contested *T. tabaci* pairs. Restricting calibration to *B. tabaci* alone favoured 10 RPM with no breadth requirement (Table S2d). The calibration set contained no mites, no *Cardinium* and no *Spiroplasma*. Performance in these groups remains unmeasured.

### Detection frequencies varied among host groups

*Hamiltonella* was detected in all 24 MEAM1 libraries and 49 of 51 MED-Q1 libraries. None of the 16 MED-Q2 libraries met the *Hamiltonella* criteria, whereas all 16 met the *Rickettsia* criteria.

*Rickettsia* also occurred in every MEAM1 library (Table 2). These comparisons overlap the calibration set. Among thrips, only two of 55 libraries labelled *T. tabaci* or *F. occidentalis* had *Wolbachia* detections. The other 53 were uncertain.

**Table 2.** Number of libraries meeting both detection criteria for each genus, grouped by deposited host and, for *Bemisia tabaci*, by mitochondrial lineage.

| **Host or lineage** | **Projects** | **Libraries** | **W** | **C** | **R** | **S** | **A** | **H** |
|---|---|---|---|---|---|---|---|---|
| *B. tabaci* MEAM1 | 2 | 24 | 0 | 4 | 24 | 0 | 0 | 24 |
| *B. tabaci* MED-Q1 | 5 | 51 | 18 | 17 | 21 | 4 | 0 | 49 |
| *B. tabaci* MED-Q2 | 2 | 16 | 11 | 1 | 16 | 0 | 0 | 0 |
| *B. tabaci* unresolved | 3 | 15 | 11 | 0 | 2 | 0 | 0 | 14 |
| *Trialeurodes vaporariorum* | 1 | 20 | 0 | 0 | 0 | 0 | 17 | 0 |
| *Aleyrodes proletella* | 1 | 24 | 24 | 0 | 0 | 0 | 2 | 0 |
| *Thrips tabaci* | 4 | 40 | 1 | 0 | 6 | 0 | 0 | 0 |
| *Frankliniella occidentalis* | 2 | 15 | 1 | 0 | 9 | 0 | 0 | 0 |
| *Megalurothrips usitatus* | 1 | 6 | 5 | 0 | 0 | 0 | 0 | 0 |
| *Stenchaetothrips biformis* | 1 | 9 | 0 | 0 | 0 | 0 | 0 | 0 |
| *Tetranychus urticae* | 11 | 166 | 117 | 10 | 26 | 3 | 0 | 0 |
| *Tetranychus cinnabarinus* | 5 | 57 | 53 | 0 | 10 | 22 | 0 | 0 |
| *Tetranychus viennensis* | 1 | 9 | 9 | 0 | 0 | 0 | 0 | 0 |
| *Tetranychus pueraricola* | 1 | 12 | 0 | 0 | 0 | 0 | 0 | 0 |
| *Tetranychus truncatus* | 1 | 6 | 0 | 0 | 0 | 0 | 0 | 0 |
| *Phytoseiulus macropilis* | 1 | 71 | 0 | 71 | 0 | 0 | 0 | 0 |
| *Panonychus citri* | 5 | 41 | 7 | 0 | 8 | 0 | 2 | 0 |
| *Neoseiulus barkeri* | 1 | 9 | 0 | 0 | 0 | 0 | 0 | 0 |
| **All hosts** | **45** | **591** | **257** | **103** | **122** | **29** | **21** | **87** |

W, *Wolbachia*. C, *Cardinium*. R, *Rickettsia*. S, *Spiroplasma*. A, *Arsenophonus*. H, *Hamiltonella*. A library may contribute to several genera. The 48 project–host combinations represent 45 BioProjects. A zero means no detection. Uncertain libraries also remain in the denominator. Table S5a gives the distribution of outcomes for each genus.

*Wolbachia* was detected in 117 of 166 libraries labelled *T. urticae* (70.5%) across ten of 11 projects. The other 49 libraries were uncertain. No library in this host group provided a *Wolbachia* non-detection for the expression analysis. In *Phytoseiulus macropilis*, all 71 libraries had *Cardinium* detections, but they came from a single project. That project therefore contributed no binary contrast either.

### Six projects qualified, but only three had mixed groups

After exclusions, the expression sample comprised 27 *Cardinium* detections and 29 non-detections from 72 runs. The six projects contained 18 experimental groups. Four groups, comprising 12 libraries, contained both call classes. In the remaining 14 groups, every included library had the same call. The number of libraries contributing direct comparisons within groups was therefore much smaller than the number used to fit the models (Table 3).

**Table 3.** Distribution of *Cardinium* calls in the six projects used for expression analysis. Counts are detections/non-detections. The final two columns separate mixed groups from groups with a single call class.

| **BioProject** | **Host** | **D / N** | **Groups with both classes** | **Other groups (D / N)** |
|---|---|---|---|---|
| PRJEB17859 | Whitefly MED-Q1 | 8 / 4 | Q50 1 / 2<br>QCK 1 / 2 | Q25 3 / 0<br>Q100 3 / 0 |
| PRJNA752712 | Whitefly MEAM1 | 4 / 8 | Thiamethoxam 1 / 2 | Acetamiprid 3 / 0<br>Imidacloprid 0 / 3<br>Susceptible 0 / 3 |
| PRJNA932705 | Whitefly MED-Q1 | 6 / 3 | None | RES1 0 / 3<br>RES2 3 / 0<br>SUDS 3 / 0 |
| PRJNA1028369 | Whitefly MED-Q1 | 3 / 3 | None | Resistant 3 / 0<br>Susceptible 0 / 3 |
| PRJNA610897 | Mite | 4 / 8 | None | IT2 0 / 4, RO1 4 / 0<br>UK6 0 / 4 |
| PRJNA910161 | Mite | 2 / 3 | RP 2 / 1 | SP 0 / 2 |

Whiteflies are *B. tabaci* and mites are labelled *T. urticae*. QCK denotes the control and Q25, Q50 and Q100 denote imidacloprid treatments. RP and SP are resistant and susceptible populations. The other labels follow the project metadata. All projects except PRJNA910161 met the post hoc mapping criterion.

In PRJNA932705, the resistant strains differed in call class, but no strain contained both classes. Adjustment for resistance status therefore preserved differences between strains. In PRJNA1028369, call class coincided with resistance group. In PRJNA610897, it identified the RO1 population.

The mixed group in PRJNA752712 contained a single detection. In PRJNA910161, only 0.8–21.2% of fragments mapped to the host reference, and the mixed resistant group contained one non-detection. In PRJEB17859, each of two mixed groups contributed one detection and two non-detections. This was the only project to pass both additional criteria. Neither group alone supplied two detections.

### Family enrichment depended on the model and the project subset

In the primary six-project analysis, the combined signed Z values were 0.043 for P450, −1.320 for GST, −0.348 for CCE and 0.522 for ABC. The smallest Holm-adjusted P was 0.747 for GST. The other three adjusted values were 1.000. The secondary UGT test across four whitefly projects gave *P* = 0.318. Excluding PRJNA910161 or PRJNA1028369 separately left all four primary families above the 0.05 threshold (Table S5e).

The planned covariate-adjusted analysis gave a different result. Across four projects and 38 libraries, relative expression was higher with detection for P450, CCE and ABC (Holm-adjusted *P* = 0.0000277, 0.000292 and 0.00000867, respectively). This analysis changed both the model and the studies included. It retained the strain comparison in PRJNA932705 and the poorly mapped libraries in PRJNA910161. It could not satisfy the protocol’s requirement for a positive primary test.

Holding the three mixed projects constant, the group-adjusted model gave Holm-adjusted P values of 0.0056 for P450, 0.0056 for CCE and 0.00075 for ABC at fixed correlation. Estimating correlation changed these to 0.400, 0.209 and 0.305, respectively (Fig. 2). After excluding the poorly mapped project, the smallest adjusted P with estimated correlation was 0.433.

**Figure 2.**
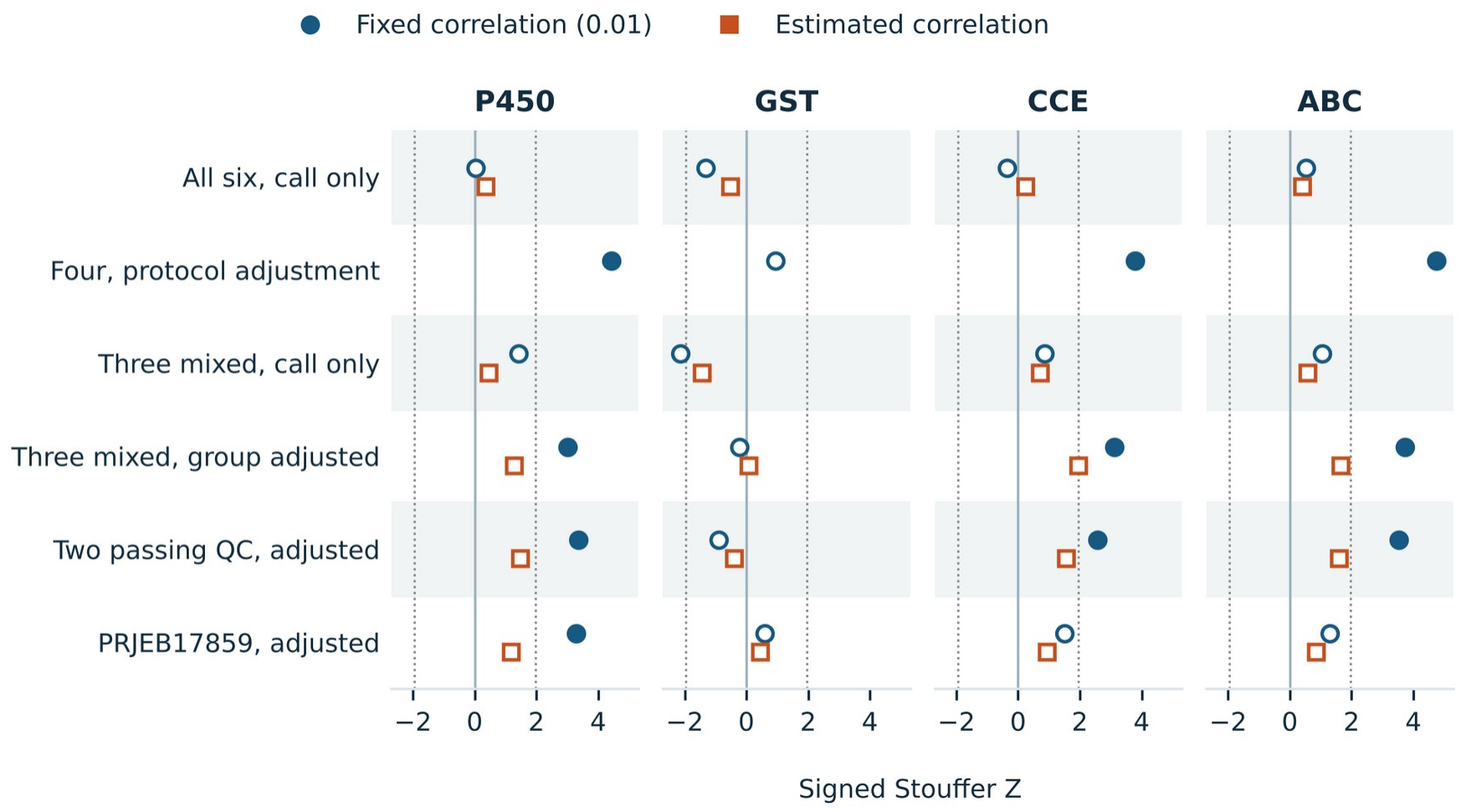
Gene-family evidence across study subsets. Positive Z indicates higher relative expression with *Cardinium* detection. Filled markers indicate Holm-adjusted *P* < 0.05 within a row and correlation setting. Dotted lines show ±1.96 before correction. The four-project analysis used resistance status in one project and group in three. Only fixed-correlation results were available for that exact model. QC denotes the host mapping criterion.

### Four projects showed nominal family differences

In the call-only models with fixed correlation, six of 24 primary family tests had nominal *P* < 0.05. P450 expression was relatively higher with detection in PRJEB17859 and GST expression lower in PRJNA752712. ABC expression was higher in PRJNA932705. In PRJNA610897, P450, CCE and ABC expression were lower in RO1 than in the two populations without detections. With estimated correlation, only the two opposing ABC associations remained below nominal 0.05 (*P* = 0.0059 and 0.0134). Both compared different strains or populations (Table S3c).

The self-contained fry test examined a different question, whether expression changed within a family without comparison to other genes. In PRJEB17859, its nominal P for P450 was 0.0445 in the call-only model. This secondary test used the same libraries and did not provide independent replication.

### A closer look at the MED-Q1 whitefly comparison

All 12 MED-Q1 libraries of PRJEB17859 contained reads mapping to *Cardinium*. The four non-detections had 4.81–9.42 mapping RPM and marker breadth of 16.8–19.5%. The eight detections had 11.58–58.72 mapping RPM. At 10 RPM, breadth cutoffs of 0–20% produced the same eight detections. A 30% cutoff left no detections. At 50 RPM and 5% breadth, only one of the 12 libraries remained positive (Table S5d). The binary contrast in this experiment divided a continuous RNA signal.

For P450, the call-only test gave *P* = 0.00052 at fixed correlation. The estimated correlation was 0.095, giving *P* = 0.150. After dose adjustment, the corresponding P values were 0.00106 and 0.244, with estimated correlation 0.132. Modelling RNA abundance continuously with estimated correlation gave *P* = 0.163 without dose and *P* = 0.175 with dose. Leaving one library out at a time gave *P* = 0.0992–0.194 for the binary test with estimated correlation (Tables S3e–f).

The exploratory gene-level model without dose adjustment yielded 21 of 88 P450 genes with transcriptome-wide adjusted *P* < 0.05. Of 41 genes assigned to the CYP3 clan, 34 had positive coefficients. Seventeen positive and two negative coefficients had nominal *P* < 0.05. Thirteen positive coefficients and no negative coefficients retained adjusted *P* < 0.05 (Tables S5f–g). These tests concern individual associations with RNA abundance. They do not establish enrichment of the family relative to the rest of the transcriptome or independence from dose.

### Four mite runs warrant verification of the host label

Of 16 selected runs, six gave a COI consensus. Four of these had matches favouring *Tetranychus truncatus* and two were consistent with the deposited taxon or species complex. The other ten gave a ribosomal consensus and could not be assessed. Three of four controls agreed with the original label and one could not be assessed (Fig. 3). This targeted sample cannot estimate a misidentification rate.

**Figure 3.**
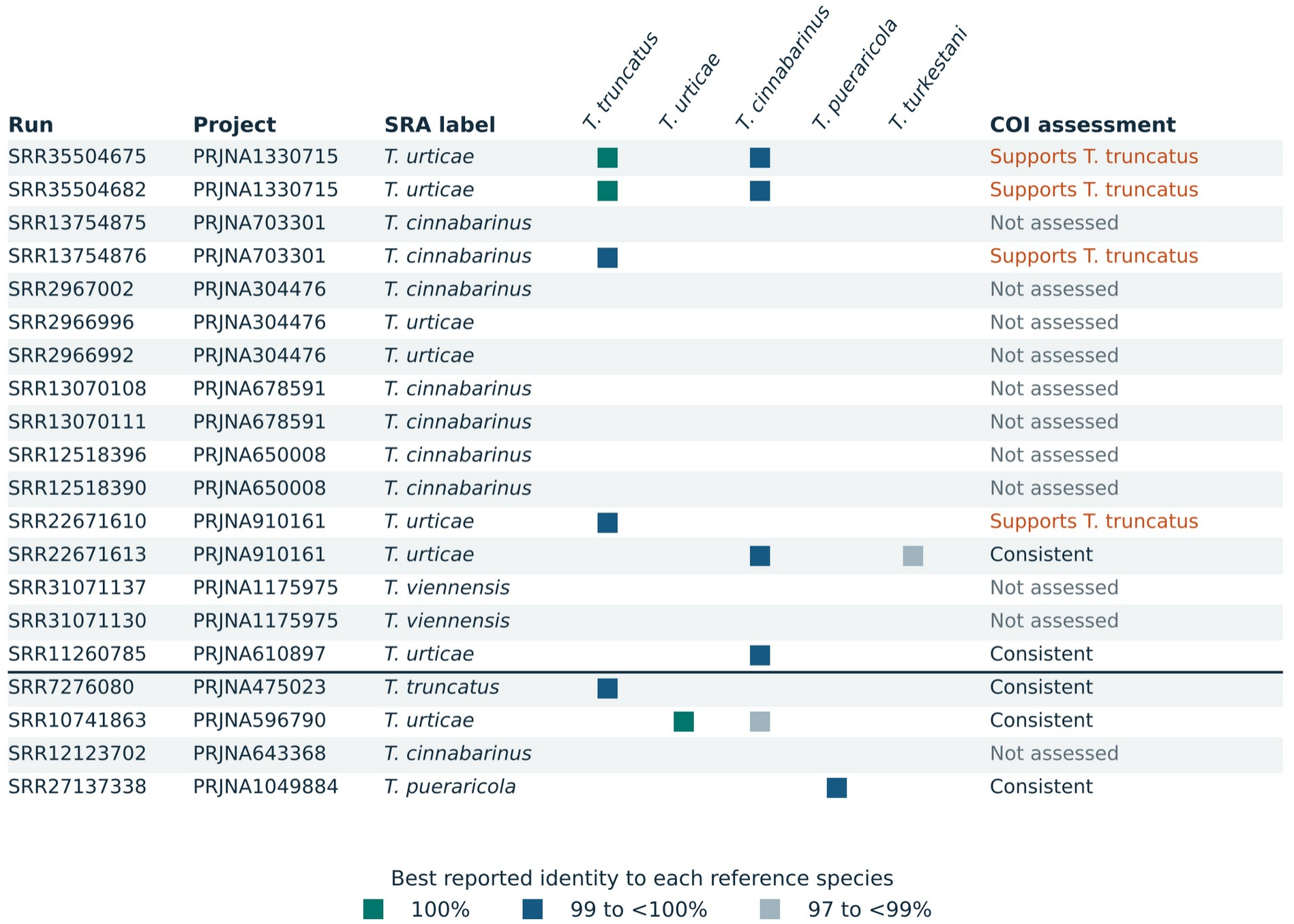
Best reported COI identity by reference species. Each coloured cell represents an alignment of at least 300 bases and ≥97% identity. Blank cells have no reported match meeting both criteria. Runs marked as not assessed had no COI consensus. The final four runs are controls. The assessment column follows Table S4a. The evidence concerns the individual run. A high identity can occur under more than one species name.

In PRJNA1330715, both flagged runs matched *T. truncatus* at 100% over 356 bases, compared with 99.11% over 447 bases for *T. cinnabarinus*. The unequal alignment spans limit the comparison. The other two matches were SRR13754876 in PRJNA703301 (99.89% over 900 bases) and SRR22671610 (99.53% over 843 bases). The latter was a non-detection in PRJNA910161. Another run from that project, SRR22671613, was consistent with the deposited *T. urticae* complex. Reassigning the entire project would obscure this difference.

## Discussion

### What the two methods resolve

The strongest classifier signal in a library need not provide the most useful biological comparison. In the *T. urticae* libraries, *Wolbachia* passed the classifier threshold in every case. Mapping and marker breadth supported 117 detections and left 49 uncertain. Treating the uncertain libraries as a negative group would have created a contrast between levels of sequence support without establishing a difference in *Wolbachia* carriage. The experimental association described by Ye et al. (2024) therefore remains untested in this collection.

The distinction also changes how calibration should be interpreted. At the selected cutoff, 99.0% of expected negatives avoided a positive call, yet only 36.2% were explicitly negative by both criteria. The difference arose largely in thrips, for which published surveys disagree about *Wolbachia* occurrence (Kumm & Moritz, 2008; Randive et al., 2024). Neither a positive classifier assignment nor a failure to recover marker breadth can resolve that disagreement in the absence of matched biological measurements.

The classifier and mapper use the same reads, so agreement does not provide independent biological confirmation. Sequence similarity, incomplete references and uneven transcription could all produce discordance. Even a well-supported signal in a whole-body sample could originate in gut contents, including prey in a predatory mite. The 71 *Cardinium* detections in *P. macropilis* warrant checking the predator and its food separately before inferring infection of the predator.

### What adjustment changes

The four-project sensitivity analysis and the primary analysis answer different questions. The primary comparison included populations with opposing expression patterns. The adjusted comparison excluded two projects, including the one in which three gene families were expressed at lower levels in the detected population. It also retained a project where resistance status could be controlled statistically but strain could not. A small adjusted P value in this subset cannot identify which part of the contrast is attributable to the bacterium.

Holding the project set constant helps isolate a second source of variation. Among the three mixed projects, adjusting for group produced family-level signals at fixed correlation. Estimating correlation weakened those signals. Correlated genes provide less independent information than their number suggests (Wu & Smyth, 2012). The estimates themselves are uncertain in small studies, so the difference between models is evidence of sensitivity to an assumption. Selecting the model with the smaller P value would conceal that uncertainty.

### Interpreting the gene-level associations

In PRJEB17859, all six libraries from Q25 and Q100 met the detection rule. All four non-detections occurred in Q50 or the control. The continuous model without dose adjustment therefore combines variation between treatments with variation among replicates receiving the same treatment. Its 13 positive CYP3 associations merit reporting, but the fitted coefficients cannot distinguish a response to imidacloprid from an association with bacterial RNA. The gene-level analysis and the competitive test also have different null hypotheses. Individual genes can covary with bacterial RNA even when the family changes no more than the transcriptome as a whole.

This distinction matters when comparing the results with the lower P450 expression observed in *Cardinium*-infected whiteflies on cotton (Liu et al., 2023). The present comparison involves variation in relative transcript abundance within pesticide treatments, with measurable bacterial RNA below the threshold. It cannot establish an opposite biological effect. Relative RNA abundance also depends on host transcription and sequencing depth, so interpreting it as bacterial cell density would require independent calibration.

Field evidence likewise concerns specific settings. In Brazilian MEAM1 whiteflies, *Rickettsia* incidence was associated with susceptibility to lambda-cyhalothrin (Dângelo et al., 2021). The most susceptible Brazilian MED population in a separate study carried both *Rickettsia* and *Arsenophonus* (Alvarez et al., 2024). In Indian whitefly populations, Barman et al. (2022) found that *Arsenophonus* and *Wolbachia* titres rose with resistance to imidacloprid and thiamethoxam. Such comparisons motivate host- and compound-specific questions. The MEAM1 and MED contrasts analysed here do not establish a relationship for other whitefly lineages.

### Limits of host assignment and study coverage

COI provided useful evidence at the run level, particularly where different runs in a project supported different assignments. It also exposed the limitations of a single best hit and of collecting references by keyword. In 11 of the 20 runs checked, the consensus came from ribosomal sequences that the search had returned together with COI, so these runs provide no evidence about the host. Both the initial host screen and the COI comparison relied on mitochondrial sequences, and the consensus depended on the reference attracting the most reads. Voucher material or an independent nuclear marker would be needed to resolve disputed names.

The project search relied on public metadata and keywords. It can miss relevant projects. Multiple libraries from one colony do not represent independent field populations. Product-name annotations can omit divergent genes, and use of a MEAM1 reference for MED libraries may introduce uneven mapping across loci. The combined statistics summarise directional evidence across heterogeneous studies. They do not estimate a shared fold change or establish biological equivalence.

## Conclusions

The key observation was the mismatch between the number of libraries available and the number providing comparisons within experimental groups. Only 12 of 56 expression libraries occurred in groups containing both call classes, and only one project retained replicated overlap after quality screening. Its non-detections contained measurable *Cardinium* RNA. The archive supports a description of bacterial signals and exploratory expression associations, while the causal contribution of symbionts to pesticide response remains unresolved.

A useful deposit would link each RNA library to its colony, host voucher, treatment, biological replicate and a symbiont measurement from the same material. Experiments intended to estimate a symbiont effect also need variation in status within comparable host backgrounds. Metadata can document that variation, but cannot create it once all replicates of a strain share the same status.

## Acknowledgements

We thank the investigators who deposited the sequencing data. Claude (Anthropic) assisted with writing and running the analysis and plotting code, literature searching, drafting and correcting the manuscript. ChatGPT (OpenAI) assisted with checking output tables and references, recomputing summary statistics, plotting figures from the analysis tables and revising the manuscript. All figures are plots of the study data drawn by code; none was produced by an image generator. The authors are responsible for the study design, interpretation and final content.

## Author contributions

Vaibhav K. Chaudhari contributed conceptualisation, methodology, software, investigation, data curation, project administration, review and editing. Tushar R. Darji contributed formal analysis and the original draft.

## Ethics

The study used public sequencing data and involved no new animal collection or handling.

## Data, scripts, code, and supplementary information availability

Table S1 identifies the SRA runs. The original processing code, manifests and protocols are archived in version 1.0.0 (Chaudhari & Darji, 2026a; https://doi.org/10.5281/zenodo.24781945). The analysis package, version 1.1.0 (Chaudhari & Darji, 2026b; https://doi.org/10.5281/zenodo.25532623), contains the input tables, scripts for recomputing the summary analyses and figures, Tables S1–S5 and the revised documentation. It also corrects the COI assessments given in version 1.0.0.

## Supporting information

Table S1 Run inventory, detection summaries, lane checks and sample flow.

Table S2 Call definitions, expectation sources, threshold comparisons and sensitivity checks. Table S3 Experimental groups, mapping quality, family tests and PRJEB17859 follow-up.

Table S4 COI assessments, reference identities, consensus sequences and check of the reference records.

Table S5 Method counts, complete host denominators, calibration, threshold sensitivity, matched study comparisons, gene-level results and rounding discrepancies (files S5a–h).

